# GlycoRNA-MF: An integrated platform for extracting glycoRNA molecular features from mass spectrometry data

**DOI:** 10.64898/2026.12.08.772463

**Authors:** Tingting Wang, Zibo Wang, Feifei Qu, Peixin Guan, Li Yi, Zhuocheng Liu, Junjie Cheng, Yixuan Xie

**Affiliations:** Department of Nutrition and Food Hygiene, School of Public Health, Southeast University, Nanjing, 210009, China; NHC Key Laboratory of Glycoconjugates Research, Fudan SANS Neuroscience Center, Shanghai Key Laboratory of Medical Epigenetics, Department of Biochemistry and Molecular Biology, School of Basic Medical Sciences, Fudan University, Shanghai 200032, China; Institutes of Biomedical Sciences, Inner Mongolia University, Hohhot 010070, China; School of Life Sciences and Food Health, Suzhou University, Suzhou, Anhui, 234000, China

## Abstract

GlycoRNAs are newly discovered glycosylated biomolecules that play important roles in immune regulation and intercellular communication. Understanding how glycoRNAs contribute to these functions requires detailed characterization of their glycan and RNA components, for which mass spectrometry (MS) has been widely employed. However, the lack of dedicated software for extracting glycoRNA features from MS data has hindered their molecular characterization. Herein, we introduce GlycoRNA-Molecular Feature (MF), a software that profiles and quantifies released glycans, modified nucleosides, and intact glyconucleosides through three complementary modes. Its user-friendly graphical interface allows users to inspect chromatographic peaks and their supporting spectral evidence and visualize relative abundances across samples. By applying GlycoRNA-MF to RNA extracts from two human glioma cell lines, we observed different *N*-glycan and nucleoside modification profiles. Overall, GlycoRNA-MF provides a new tool for glycoRNA profiling that can be employed in diverse biological systems and conditions.

## Introduction

Glycosylation is one of the most abundant and structurally diverse modifications of biomolecules^1^. Glycans conjugated to proteins and lipids constitute the glycocalyx on the cell surface, which serves as a critical mediator of cell–cell communication, pathogen recognition, and immune regulation^1^. Meanwhile, RNAs are decorated with more than 170 post-transcriptional modifications, which confer diverse structures and functions by altering base pairing, stability, and RNA–protein interactions^2^. Because glycosylation occurs predominantly within the secretory pathway, whereas RNAs are largely confined to the nucleus and cytoplasm, a connection between these two modifications was long considered unlikely^3^. Recent studies have challenged this view by demonstrating that small noncoding RNAs are modified with sialylated *N*-glycans and presented on the cell surface^3^. These glycosylated RNAs, termed glycoRNAs, establish RNA as a third scaffold for glycosylation in addition to proteins and lipids. More recently, heparan sulfate was shown to organize glycoRNAs on the cell surface, with 6-*O*-sulfated heparan sulfate required for the assembly of glycoRNAs and RNA-binding proteins into ribonucleoprotein clusters^4^.

Since their discovery, considerable progress has been made in understanding the biogenesis and functions of glycoRNAs. GlycoRNA biogenesis relies on the canonical *N*-glycosylation machinery, and recent evidence further indicates that lysosomal catabolism contributes to this process^3,5^. The lysosomal aspartylglucosaminidase (AGA) couples glycoprotein degradation to glycoRNA production, suggesting that glycans released from degraded glycoproteins may be reused for RNA glycosylation. Functionally, sialylated glycoRNAs serve as ligands for Siglec receptors, assemble with cell-surface RNA-binding proteins into nanoscale clusters that facilitate the cellular entry of cell-penetrating peptides, and contribute to neutrophil recruitment during inflammation^3,6,7^. In tumors, metabolic reprogramming toward aerobic glycolysis suppresses glycoRNA biogenesis through c-Myc-mediated repression of the RNA-modifying enzyme DTWD2, which remodels cell-surface glycoRNAs and impairs antitumor immunity^8^. Beyond the cell surface, glycoRNAs are carried by extracellular vesicles (EVs) with vesicle type–specific profiles and regulate the uptake of EVs by recipient cells^9^. Collectively, these findings position glycoRNAs as active participants in intercellular communication and immune regulation, and raise fundamental questions regarding their molecular composition and how it varies across biological contexts^10,11^.

Addressing these questions requires analytical methods capable of resolving glycoRNAs at the molecular level. Imaging-based strategies have enabled the visualization of glycoRNAs in their native cellular context. In particular, the sialic acid aptamer and RNA *in situ* hybridization-mediated proximity ligation assay (ARPLA) achieves spatial imaging of specific glycoRNAs in single cells through the dual recognition of glycan and RNA moieties^12^. Subsequent strategies, including the hierarchical coding strategy (HieCo2), dual-recognition Förster resonance energy transfer (drFRET), and GlycoRNA-Lighted *In situ* Nano-Tracking (GLINT), have further enabled the tracking of multiple RNA-specific glycosignatures on the cell surface and in EVs^13–15^. In addtion, sialic acids on glycoRNAs can be labeled through incorporation of azido sugars or RNA-optimized periodate oxidation and aldehyde labeling (rPAL), and the resulting sialic acid-associated signals can be visualized by RNA gel blotting to assess the expression levels of glycoRNAs^3,16^. Although these approaches report the presence, localization, and relative abundance of glycoRNAs, they rely on the recognition of sialic acids or specific RNA sequences and therefore cannot resolve the glycan composition or the chemical linkage between glycans and RNA. Such molecular features must be determined by mass spectrometry (MS)^17^. Therefore, we previously developed GlycanDIA and SWAMNA, two MS-based workflows for characterization of glycans and modified nucleosides, respectively, which enabled the profiling of *N*-glycans on glycoRNAs and the identification of the modified nucleoside 3-(3-amino-3-carboxypropyl)uridine (acp^3^U) as the glycan attachment site^16,18,19^.

Despite these advances, the analysis of MS data from glycoRNA samples remains challenging. The low abundance of glycoRNAs, together with the inherent heterogeneity of glycans and the diversity of RNA modifications, generates complex datasets that require dedicated computational tools. Software for glycan analysis is relatively well established. Glycomics tools such as GlycoWorkbench, GlycoGenius, and the deep learning-based CandyCrunch enable the automated assignment of glycan compositions and structures, and glycoproteomics search engines such as pGlyco3 and MSFragger-Glyco allow the large-scale identification of intact glycopeptides^20–24^. Similarly, tools including NuMo Finder, Nucleos’ID, Pytheas, and NucleicAcidSearchEngine have been developed for the identification of modified nucleosides and oligonucleotides^19,25–27^. However, these tools are solely designed for either glycans or nucleic acids. Consequently, the glycan and RNA components of glycoRNAs are processed through separate pipelines with individual preprocessing procedures and data formats, and the results must be integrated manually. To our knowledge, no dedicated software has yet been developed to address the specific features of glycoRNA data.

Herein, we report GlycoRNA-MF (**Figure 1**), the first software to our knowledge specifically designed to analyze glycoRNA mass spectrometry data. GlycoRNA-MF integrates the analysis of glycans, nucleosides, and glyconucleosides through three modes, namely Glycan mode, RNA mode, and Glycan+RNA mode. Each mode follows a streamlined workflow that performs mass calibration, extracted ion chromatogram (EIC) generation, denoising and smoothing, peak detection and integration, isotope and charge-state assignment, and extraction of diagnostic fragment ions from tandem mass spectra (**Figure 1A**). The processed features are exported in a standardized text format for downstream searching with GlycanDIA Finder and NuMo Finder or manual inspection in Skyline. Importantly, Glycan+RNA mode combines glycan and nucleoside libraries with diagnostic ions from both classes to detect glyconucleosides, including acp^3^U–GlcNAc and the isomeric galactosyl- and mannosyl-queuosine (galQ and manQ). In addition, GlycoRNA-MF provides built-in visualization modules that directly generate extracted compound chromatograms (ECCs) to display overall profiles, heatmaps to compare the relative abundances of individual features across samples, and bar plots to illustrate changes in glycan subtypes and nucleoside modifications between conditions. By applying GlycoRNA-MF to small RNA extracts from the human glioma cell lines U251 and LN229, we profiled 36 *N*-glycan compositions. Interestingly, U251 showed a higher glycosylation signal but a lower level of acp^3^U modification than LN229, suggesting an inverse relationship between RNA glycosylation and acp^3^U modification in these two cell lines. Overall, GlycoRNA-MF provides a new tool for glycoRNA profiling that can be employed in diverse biological systems and conditions.

**Figure 1.**
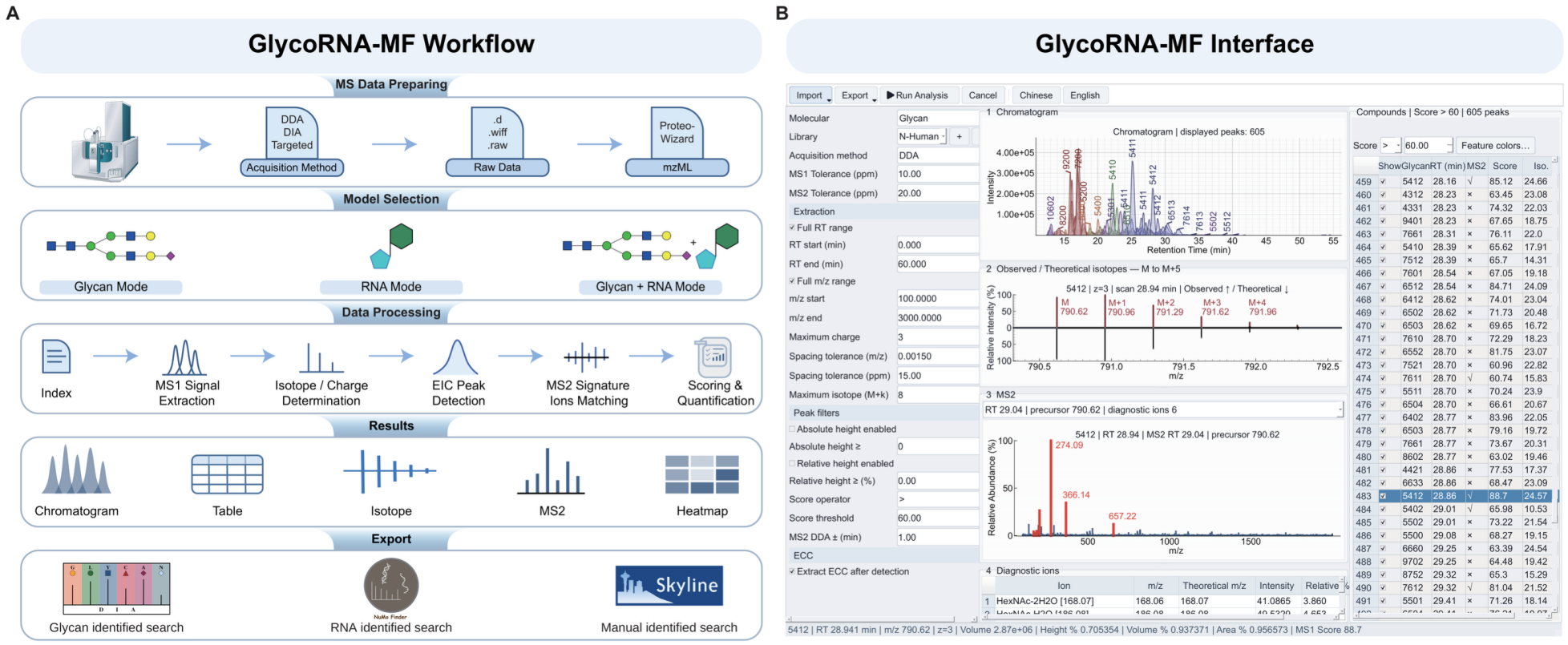
GlycoRNA-MF workflow and user interface. **(A)** Mass spectrometry data acquired by data-dependent acquisition (DDA), data-independent acquisition (DIA), or targeted acquisition are converted from vendor formats to mzML using ProteoWizard. The user selects Glycan, RNA, or Glycan+RNA mode according to the analyte. The workflow indexes the data, extracts MS1 signals, assigns isotope envelopes and charge states, detects peaks in extracted ion chromatograms (EICs), matches diagnostic MS/MS ions, and scores and quantifies the resulting features. The software displays chromatograms, feature tables, isotope envelopes, MS/MS spectra, and heatmaps. Results can be exported for downstream analysis with GlycanDIA Finder, NuMo Finder, or Skyline. **(B)** Glycan mode interface showing the extraction settings, chromatogram, feature table, and detailed views for a selected triply charged feature at a precursor *m/z* of 790.62, including observed and theoretical isotope envelopes, the associated MS/MS spectrum, and matched diagnostic ions.

## Results

### Establishing the GlycoRNA-MF workflow

GlycoRNAs consist of both glycan and RNA components. Depending on sample preparation, MS analysis can provide information on three classes of molecules derived from glycoRNAs: released glycans, nucleosides, and glyconucleosides. To extract the MS signals corresponding to these molecules, we designed the GlycoRNA-MF workflow to characterize precursor isotope patterns and match diagnostic fragment ions (**Figure 1A**). First, raw MS data acquired by data-dependent acquisition (DDA), data-independent acquisition (DIA), or targeted acquisition and stored in vendor-specific formats (e.g., .d, .wiff, and .raw) are converted to the mzML format using ProteoWizard^28^. This step allows the workflow to process data from different acquisition methods and instrument platforms, thereby broadening the applicability of GlycoRNA-MF. Second, users select one of three modes according to the molecules of interest. Glycan mode uses a glycan library to define targets for signal extraction and oxonium ions to support peak assignment. RNA mode uses a nucleoside library and the characteristic neutral loss of ribose during fragmentation. Additionally, Glycan+RNA mode combines glycan and nucleoside features to define glyconucleoside targets. Following mode selection, the software extracts MS1 signals for each library target and uses the spacing between isotopic peaks to determine the precursor charge state. The software calibrates both *m/z* and retention time and applies denoising and smoothing to each extracted ion chromatogram (EIC) before peak detection. It then matches the fragment ions observed in the corresponding MS/MS spectra to the expected signature ions for the selected mode. Finally, GlycoRNA-MF scores each feature assignment and integrates the appropriate chromatographic trace for quantification. GlycoRNA-MF outputs a feature table with peak assignments, scores, and relative abundances, together with extracted compound chromatograms (ECCs), isotope patterns, and labeled MS/MS spectra. The software also generates heatmaps and bar plots to visualize feature abundances across samples. Importantly, the processed features can be exported in formats compatible with GlycanDIA Finder and NuMo Finder, which we previously developed for the identification of glycans and modified nucleosides, respectively,^18,19^ or in a standardized text format for manual inspection in Skyline^29^.

To facilitate data analysis and allow users to inspect individual peak assignments, we organized the GlycoRNA-MF graphical interface into three panels (**Figure 1B**). In the left panel, users select the analysis mode, library, and acquisition method, set the MS1 and MS/MS mass tolerances, and specify the retention time and *m/z* ranges for signal extraction. The feature table on the right lists the detected peaks together with their retention times, scores, and the availability of MS/MS spectra. Users can filter the table by score and select a peak for closer inspection in the central panel. This panel displays the chromatogram, compares the observed and theoretical isotope patterns, and labels the matched diagnostic ions in the MS/MS spectrum. A table below the spectrum lists the measured and theoretical *m/z* values and intensities of the matched ions. For example, the selected glycan feature shows the isotope pattern of a triply charged precursor at *m/z* 790.62 in the scan at 28.94 min and six matched diagnostic ions in the associated MS/MS spectrum (e.g., *m/z* 274.09 and 366.14).

### Glycan profiling and quantification in Glycan mode

Glycans can be released using PNGase F or chemical methods and analyzed by MS to determine their compositions and relative abundances. To extract this information, we developed Glycan mode, which supports the extraction and quantification of both *N*-glycans and *O*-glycans (**Figure 2A**). Specifically, users can select a built-in library for human, mouse, or plant samples. These libraries are derived from pGlyco3 entries collected from public glycan repositories^23^. Glycan mode uses the selected library to define candidate compositions for MS1 signal extraction. One challenge in assigning a glycan composition is that two fucose (Fuc) residues are only 1.0204 Da heavier than one *N*-acetylneuraminic acid (Neu5Ac) residue. As a result, the M+1 isotope peak of a Neu5Ac-containing glycan can be mistaken for the monoisotopic peak of a glycan containing two Fuc residues in its place. Our software therefore checks for a peak one isotope spacing below the candidate precursor (M−1) to assess whether the selected peak is monoisotopic. In addition, *N*-glycolylneuraminic acid (Neu5Gc) contains one more oxygen atom than Neu5Ac, just as hexose (Hex) contains one more oxygen atom than Fuc. Glycan compositions that differ only by the exchange of Neu5Ac + Hex for Neu5Gc + Fuc thus have the same precursor mass. To distinguish these compositions, Glycan mode examines the MS/MS spectrum for diagnostic oxonium ions characteristic of Neu5Ac or Neu5Gc. Finally, Glycan mode scores each extracted feature, integrates its extracted ion chromatogram (EIC) peak for quantification, and generates chromatograms and heatmaps to visualize glycan profiles and compare relative abundances across samples.

**Figure 2.**
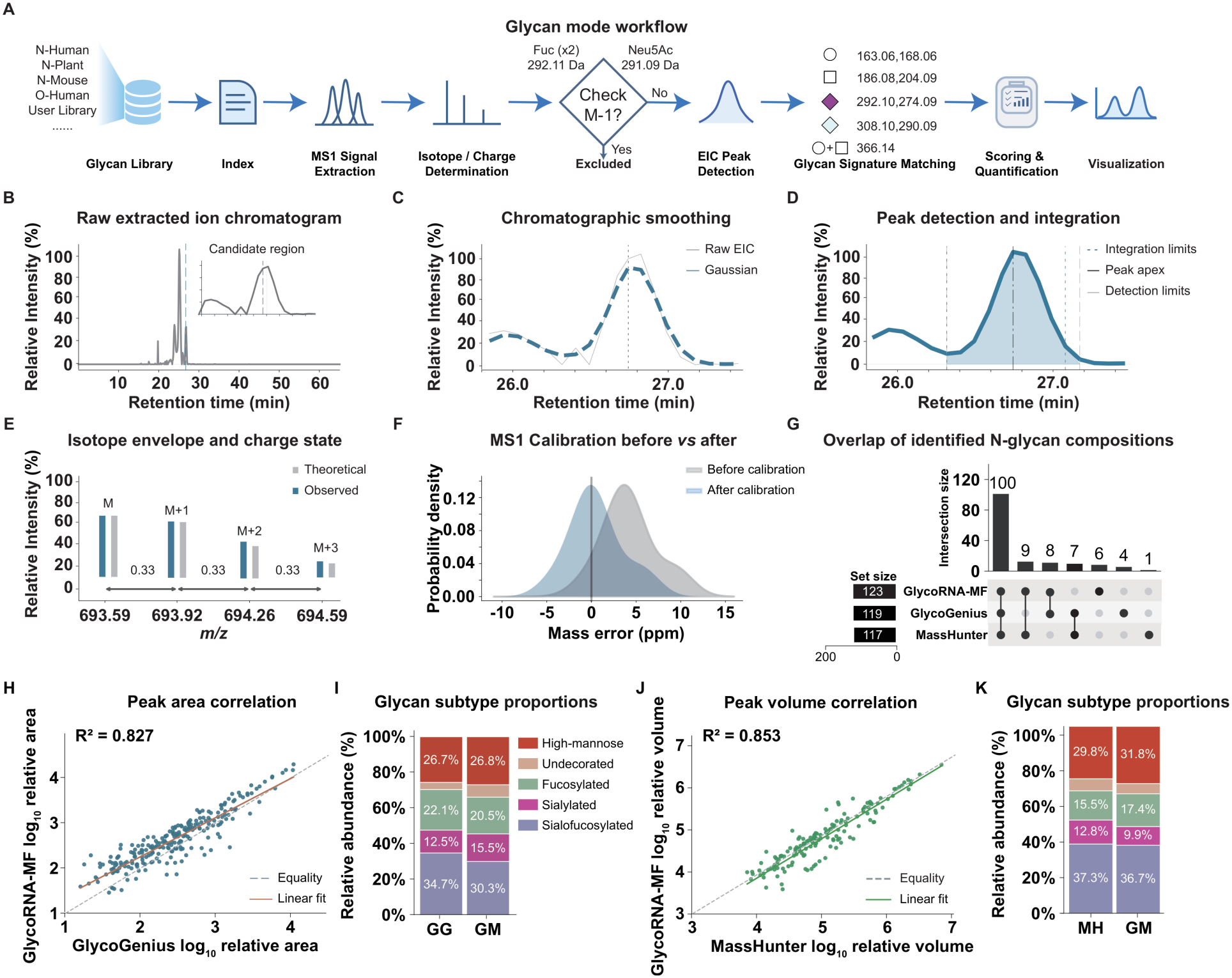
*N*-glycan feature extraction and quantification in Glycan mode. **(A)** Glycan mode workflow from library selection and MS1 signal extraction to isotope and charge-state assignment, EIC peak detection, diagnostic ion matching, scoring, and quantification. The M−1 check screens for candidate monoisotopic signals that may correspond to the M+1 isotope peak of another glycan. **(B–D)** Representative raw EIC with a candidate peak region **(B)**, Gaussian smoothing of the EIC **(C)**, and peak detection and integration **(D)**. The shaded region in **(D)** indicates the integrated peak area. **(E)** Observed and theoretical isotope envelopes for a representative glycan feature. The approximately 0.33 *m/z* spacing between adjacent isotope peaks is consistent with a charge state of 3+. **(F)** Precursor mass error distributions before and after MS1 calibration. **(G)** UpSet plot showing the overlap of *N*-glycan compositions profiled from A549 cells using GlycoRNA-MF, GlycoGenius, and MassHunter. The three tools returned 123, 119, and 117 compositions, respectively, with 100 shared across all three. **(H)** Comparison of log_10_-transformed relative peak areas for matched features profiled by GlycoRNA-MF and GlycoGenius (*R*^2^ = 0.827). **(I)** *N*-glycan subtype proportions calculated from relative peak areas for the two tools. **(J)** Comparison of log_10_-transformed relative peak volumes for matched features profiled by GlycoRNA-MF and MassHunter (*R*^2^ = 0.853). **(K)** *N*-glycan subtype proportions calculated from relative peak volumes for the two tools. In **(H)** and **(J)**, solid lines show the linear fits and dashed lines indicate equality. GG, GlycoGenius. GM, GlycoRNA-MF. MH, MassHunter.

To illustrate how Glycan mode extracts and quantifies an individual feature, we examined the representative H5N4F1A1 *N*-glycan peak. Glycan mode identifies a candidate peak region in the raw EIC (**Figure 2B**), applies Gaussian smoothing (**Figure 2C**), and locates the peak apex and integration limits to calculate the peak area (**Figure 2D**). For this feature, the observed isotope envelope closely matched the theoretical envelope, and the spacing of approximately 0.33 *m/z* between adjacent isotope peaks indicated a charge state of 3+ (**Figure 2E**). MS1 calibration shifted the precursor mass error distribution closer to 0 ppm, reducing the systematic mass offset (**Figure 2F**). For quantification, Glycan mode supports both abundance and volume measurements (**Figure S1**). Abundance is calculated as the area under the curve (AUC) of the selected EIC peak and therefore measures the signal from the selected ion over its elution interval. To calculate volume, the intensities of co-eluting ions assigned to the same feature are summed at each retention time to generate an extracted compound chromatogram (ECC). The area under the ECC peak gives the volume, which captures the combined signal from the contributing ions.

To evaluate *N*-glycan feature extraction and quantification by GlycoRNA-MF, we analyzed *N*-glycans released from A549 cells. The extracted compound chromatogram (ECC) generated by Glycan mode for native *N*-glycans showed features from all five classes, including prominent high-mannose peaks at approximately 16–18 min and several sialofucosylated peaks at approximately 25–30 min (**Figure 3A**). To examine the MS/MS evidence for a representative sialofucosylated feature, we inspected the spectrum associated with the candidate composition H5N4F1S2 (**Figure 3B**). The spectrum contained oxonium ions at *m/z* 163.06 (Hex), 292.09 (Neu5Ac), and 366.14 (Hex+HexNAc), together with a fragment at *m/z* 657.24 consistent with Hex+HexNAc+Neu5Ac. The Neu5Ac-containing fragments supported the presence of sialic acid in this feature.

**Figure 3.**
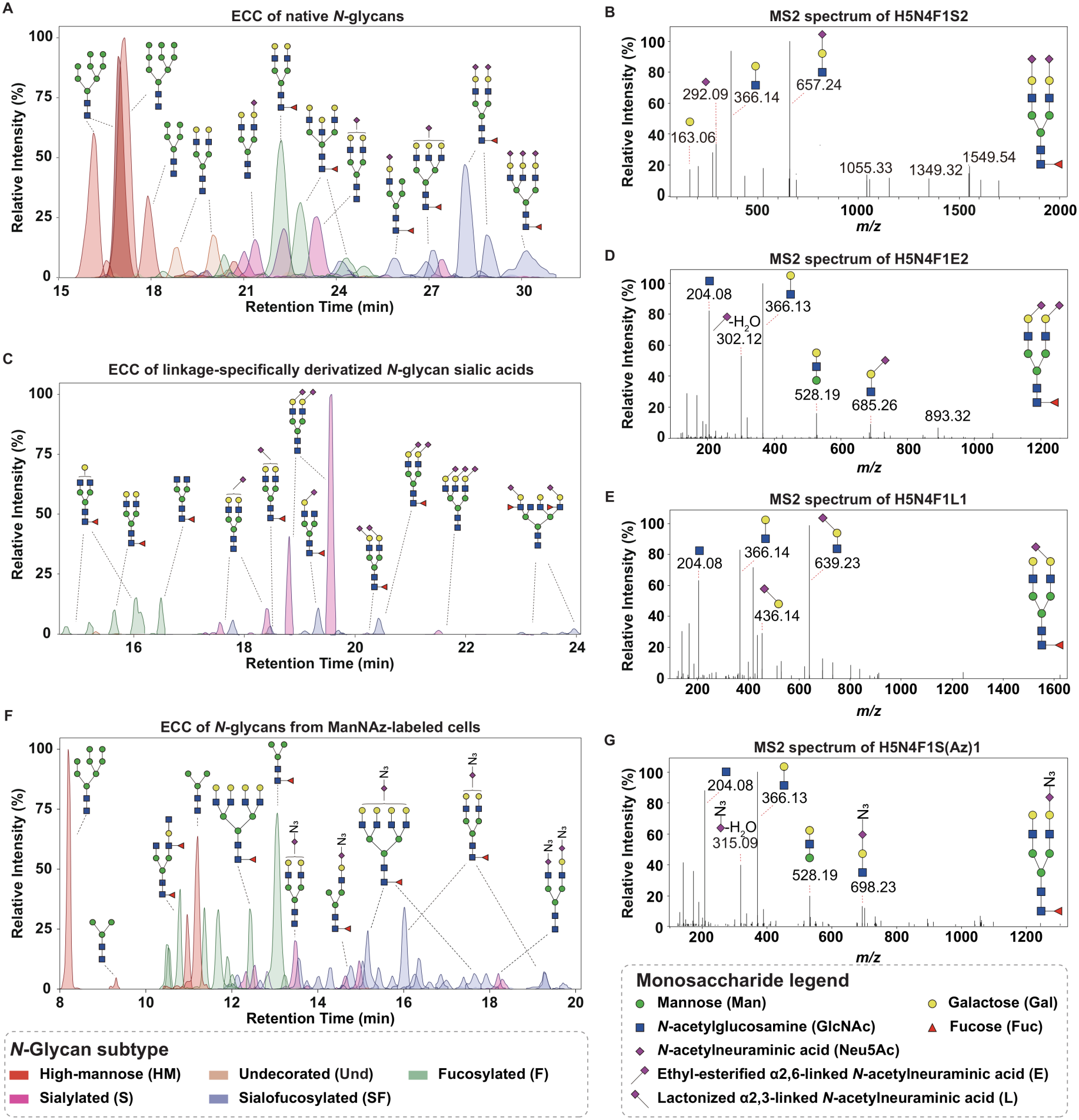
Glycan mode profiling of native, linkage-derivatized, and metabolically labeled *N*-glycans. **(A)** Extracted compound chromatogram (ECC) of native *N*-glycans released from A549 cells, with representative peak annotations and colors indicating *N*-glycan subtypes. **(B)** Representative MS/MS spectrum for H5N4F1S2, showing glycan fragments at *m/z* 163.06, 292.09, 366.14, and 657.24. **(C)** ECC of IgG *N*-glycans following sialic acid linkage-specific derivatization. E denotes ethyl-esterified α2,6-linked sialic acid and L denotes lactonized α2,3-linked sialic acid. **(D, E)** Representative MS/MS spectra for the features labeled H5N4F1E2 **(D)** and H5N4F1L1 **(E)**. Product ions at *m/z* 685.26 and 639.23 are consistent with fragments containing ethyl-esterified and lactonized sialic acids, respectively. **(F)** ECC of *N*-glycans from HEK293 cells labeled with *N*-azidoacetylmannosamine (ManNAz). **(G)** Representative MS/MS spectrum for H5N4F1S(Az)1, with ions at *m/z* 315.09 and 698.23 supporting the presence of ManNAz-derived sialic acid.

We then compared the GlycoRNA-MF results with those obtained using GlycoGenius and MassHunter. GlycoGenius is a recently developed open-source tool that automates glycan composition assignment, scoring, and peak area quantification from MS data^21^. MassHunter has an established workflow for molecular feature extraction in *N*-glycan profiling^30^. It served as the reference for peak volume quantification. We first examined the number and overlap of candidate *N*-glycan compositions profiled by the three tools. GlycoRNA-MF, GlycoGenius, and MassHunter profiled 123, 119, and 117 compositions, respectively. Of the 135 compositions profiled across the three tools, 100 were shared by all three (**Figure 2G**). To examine the distribution of the retained features, we plotted the scores reported by each tool against precursor *m/z* (**Figures S2–S4**). GlycoRNA-MF and GlycoGenius reported scores across much of their retained ranges, while many MassHunter features received scores at the upper end of its scoring scale. This indicates that GlycoRNA-MF scores can be used to rank candidate features in this dataset.

We next compared the two quantitative measures at the level of individual chromatographic peaks. For abundance, the relative peak areas obtained with GlycoRNA-MF and GlycoGenius were strongly correlated across matched peaks (*R*^2^ = 0.827, **Figure 2H**). The peak area-based profiles showed similar glycan class distributions (**Figure 2I**). GlycoRNA-MF reported a lower proportion of sialofucosylated *N*-glycans (30.3% vs. 34.7%) and a slightly higher proportion of high-mannose *N*-glycans (26.8% vs. 26.7%), with broadly comparable proportions for the remaining classes. For volume, the relative peak volumes obtained with GlycoRNA-MF and MassHunter were also strongly correlated across matched peaks (*R*^2^ = 0.853, **Figure 2J**). The volume-based class profiles were closely aligned (**Figure 2K**). For example, sialofucosylated *N*-glycans were the most abundant class in both profiles, accounting for 36.7% of the total signal in GlycoRNA-MF and 37.3% in MassHunter. Overall, Glycan mode yielded *N*-glycan profiles consistent with those obtained using the two reference tools at both the individual peak and glycan subtype levels.

### Extracting modified glycans using Glycan Mode

Native sialylated glycans that differ only in sialic acid linkage have the same precursor mass and can be difficult to separate chromatographically^31^. Linkage-specific ethyl esterification introduces different mass shifts for α2,3- and α2,6-linked sialic acids^31^. During carbodiimide-mediated derivatization in ethanol, α2,3-linked sialic acid undergoes intramolecular lactonization (L, −18.011 Da), whereas α2,6-linked sialic acid forms an ethyl ester (E, +28.031 Da). To profile the derivatized sialylated *N*-glycans, we employed a user-defined library that incorporated the corresponding mass shift for each α2,3- or α2,6-linked sialic acid residue. The resulting ECC of derivatized IgG *N*-glycans showed features corresponding to both lactonized and ethyl-esterified *N*-glycans (**Figure 3C**). We examined the features labeled H5N4F1E2 and H5N4F1L1 as representative examples. The MS/MS spectrum of the feature labeled H5N4F1E2 contained a diagnostic ion at *m/z* 685.26, consistent with a Hex+HexNAc fragment carrying an ethyl-esterified sialic acid (**Figure 3D**). The corresponding ion in the H5N4F1L1 spectrum appeared at *m/z* 639.23, consistent with a Hex+HexNAc fragment carrying a lactonized sialic acid (**Figure 3E**). These fragments supported the α2,6- and α2,3-linkage assignments, respectively.

Metabolic labeling with *N*-azidoacetylmannosamine (ManNAz) is widely used to detect glycoRNAs^3^. Cells convert ManNAz into *N*-azidoacetylneuraminic acid (SiaNAz), which can be incorporated into sialylated glycans. Because incorporation efficiency varies among cell types, the extent of labeling is important for interpreting glycoRNA signals. To examine SiaNAz incorporation into cellular *N*-glycans, we analyzed ManNAz-labeled HEK293 cells using a user-defined library that included a mass increase of 41.001 Da for each Neu5Ac residue replaced by SiaNAz. The ECC showed several SiaNAz-containing *N*-glycan features (**Figure 3F**). For the representative feature H5N4F1S(Az)1, the MS/MS spectrum contained a diagnostic ion at *m/z* 315.09 corresponding to dehydrated SiaNAz and a fragment at *m/z* 698.23 consistent with Hex+HexNAc+SiaNAz (**Figure 3G**). Together, these ions confirmed the presence of ManNAz-derived sialic acid in this feature. Recently, *O*-glycans have also been reported in RNA preparations from mammalian cell lines and colon organoids, providing a rationale for including *O*-glycans in glycoRNA profiling^32^. To profile released *O*-glycans, we used a user-defined library of common *O*-glycan compositions with masses calculated for their reduced forms. The resulting ECC showed multiple chromatographic peaks corresponding to candidate reduced *O*-glycan compositions (**Figure S5**). Collectively, these examples demonstrate that Glycan mode can be used to extract modified *N*-glycans and *O*-glycans.

### Profiling of nucleosides with the RNA mode

In addition to glycan profiling, characterizing glycoRNAs requires analysis of the RNA component, particularly its modified nucleosides^16,33^. For nucleoside profiling, glycoRNAs are typically enriched and enzymatically digested to individual nucleosides for LC–MS/MS analysis. To profile the resulting canonical and modified nucleosides, we designed RNA mode to check each chromatographic peak for MS/MS coverage before matching nucleoside-specific fragment ions (**Figure 4A**). RNA mode first extracts MS1 signals for targets in a built-in MODOMICS or user-defined nucleoside library^34^. After assigning the isotope envelope and charge state, the software detects peaks in the EICs and checks each peak for an associated MS/MS scan. For peaks with MS/MS coverage, RNA mode matches nucleoside-specific fragment ions and scores the corresponding features. In RNA mode, DIA features are quantified by integrating the assigned MS/MS product-ion chromatogram and displayed in the ECC. The representative ECC of HEK293 small RNA showed peaks corresponding to all four canonical nucleosides, along with several modified nucleosides (**Figure 4B**).

**Figure 4.**
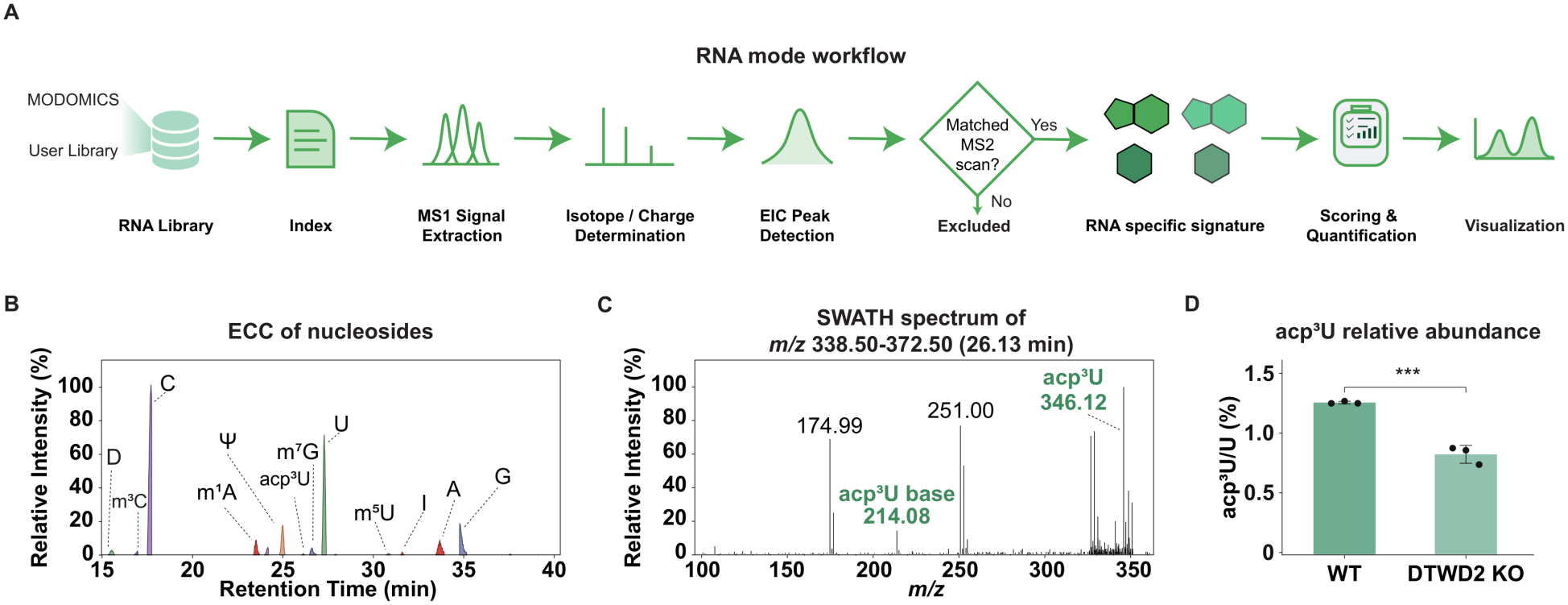
Nucleoside profiling and acp^3^U quantification in RNA mode. **(A)** RNA mode workflow for library-based MS1 extraction, isotope and charge-state assignment, and EIC peak detection. Peaks associated with an MS/MS scan are retained for nucleoside-specific fragment matching, scoring, and quantification. **(B)** Representative ECC of canonical and modified nucleosides from a HEK293 small RNA digest. **(C)** SWATH MS/MS spectrum acquired at 26.13 min in the *m/z* 338.50–372.50 isolation window, showing the acp^3^U precursor at *m/z* 346.12 and the acp^3^U nucleobase fragment at *m/z* 214.08. **(D)** acp^3^U-to-uridine (acp^3^U/U) signal ratios in wild-type (WT) and *DTWD2*-knockout (KO) HEK293 cells. Three measurements are shown per group. acp^3^U, 3-(3-amino-3-carboxypropyl)uridine.

3-(3-amino-3-carboxypropyl)uridine (acp^3^U) has been reported as an *N*-glycan attachment site in glycoRNAs^16^. We therefore examined the MS/MS evidence for the acp^3^U assignment. At 26.13 min, the SWATH isolation window (*m/z* 338.50–372.50) included the acp^3^U precursor at *m/z* 346.12, and the spectrum contained a diagnostic nucleobase fragment at *m/z* 214.08, consistent with the loss of ribose (**Figure 4C**). Given the reported role of DTWD2 in acp^3^U formation in RNA, we next compared acp^3^U levels in wild-type and *DTWD2*-knockout cells. The relative abundance of acp^3^U in *DTWD2*-knockout cells was approximately one-third lower than in wild-type cells (**Figure 4D**), consistent with previous studies implicating DTWD2 in acp^3^U biosynthesis^35^. These results suggest that RNA mode can profile modified nucleosides and monitor their changes.

### Detection of glyconucleosides with the Glycan+RNA mode

To examine the glycan and nucleoside moieties together, we analyzed intact glyconucleosides released by RNA digestion, in which each sugar remains attached to its corresponding nucleoside so that both can be characterized within the same precursor ion. To extract these features, we designed Glycan+RNA mode to evaluate MS/MS evidence for both moieties of each candidate glyconucleoside (**Figure 5A**). Glycan+RNA mode first extracts MS1 signals for precursor targets in a user-defined glyconucleoside library^36^. After assigning isotope envelopes and charge states, the software detects peaks in the EICs and searches the associated MS/MS spectra for diagnostic fragment ions and neutral losses. It then uses the combined evidence to score each candidate and integrates the chromatographic peak for quantification.

**Figure 5.**
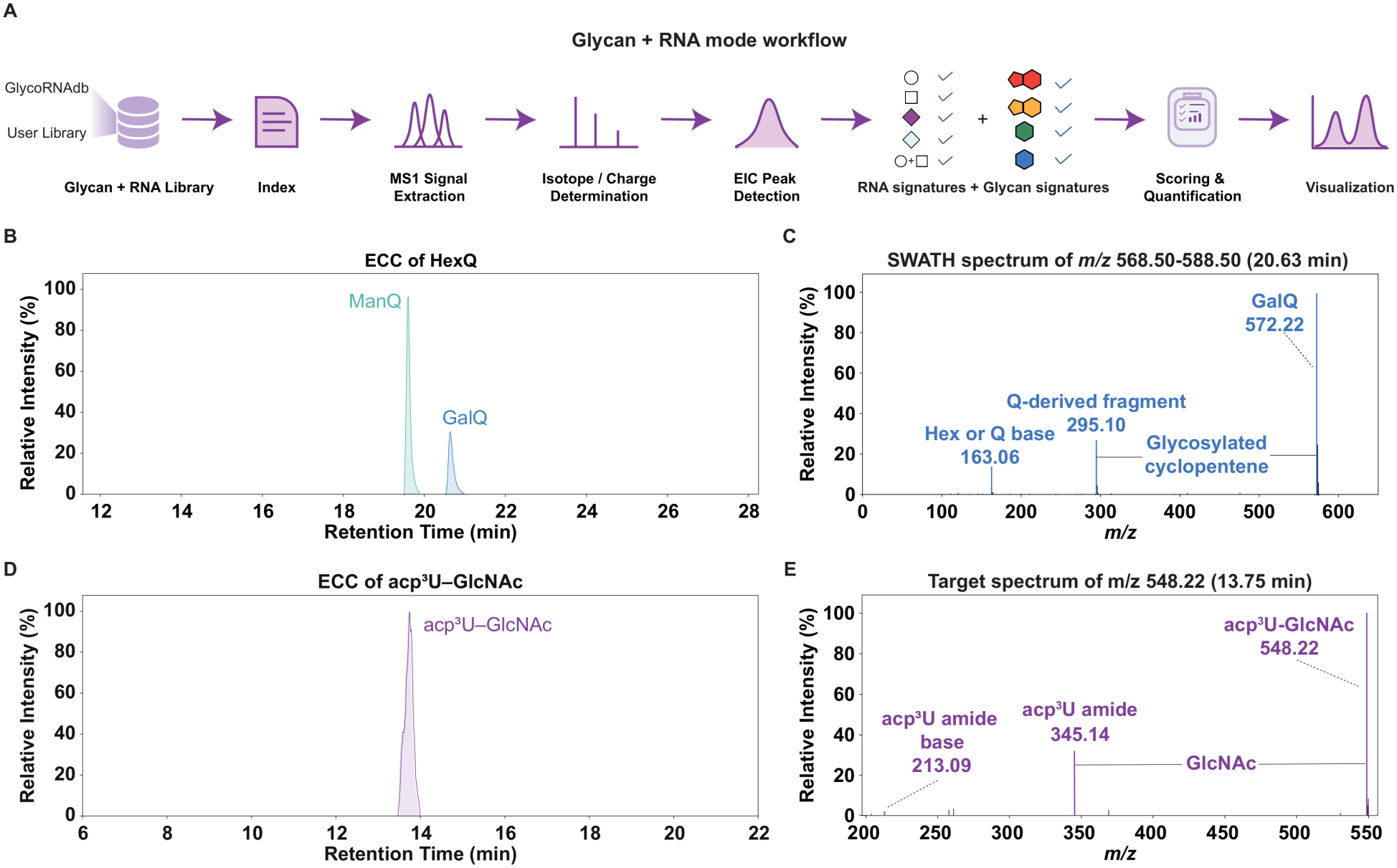
Glyconucleoside profiling in Glycan+RNA mode. **(A)** Glycan+RNA mode workflow for extracting candidate glyconucleoside features from a user-defined library and matching diagnostic ions and neutral losses from the glycan and nucleoside moieties. **(B)** ECC of hexosylated queuosine (HexQ), showing resolved peaks annotated as mannosylqueuosine (ManQ) and galactosylqueuosine (GalQ). **(C)** SWATH MS/MS spectrum of the later-eluting GalQ feature at 20.63 min, acquired in the *m/z* 568.50–588.50 isolation window. The spectrum shows the precursor at *m/z* 572.22 and product ions at *m/z* 295.10 and 163.06. The ion at *m/z* 163.06 could arise from hexose or the queuosine base. **(D)** ECC of acp^3^U–GlcNAc with a peak at 13.75 min. **(E)** Targeted MS/MS spectrum of acp^3^U–GlcNAc at *m/z* 548.22. The product ion at *m/z* 345.14 was assigned to acp^3^U amide after loss of GlcNAc (203.08 Da), and the ion at *m/z* 213.09 was assigned to the acp^3^U amide base after subsequent loss of ribose (132.05 Da).

We first examined hexosylated queuosine (HexQ), which occurs in tRNA as mannosylqueuosine (ManQ) and galactosylqueuosine (GalQ)^37^. These two glyconucleosides have the same precursor mass but differ in the hexose attached to queuosine and showed different retention times on the PGC column. The HexQ ECC showed two resolved peaks, with ManQ eluting before GalQ (**Figure 5B**). For the later-eluting peak at 20.63 min, the SWATH isolation window (*m/z* 568.50–588.50) included the HexQ precursor at *m/z* 572.22. The associated spectrum contained a queuosine-derived fragment at *m/z* 295.10 and a fragment at *m/z* 163.06 that could arise from hexose or the queuosine base (**Figure 5C**). The precursor and fragment signals supported the HexQ assignment for the later-eluting peak.

We next examined acp^3^U–GlcNAc because acp^3^U has been reported as an *N*-glycan attachment site in glycoRNAs^16^. The ECC showed a peak at 13.75 min (**Figure 5D**). In the targeted MS/MS spectrum acquired at this retention time, the precursor at *m/z* 548.22 yielded a product ion at *m/z* 345.14 assigned to acp^3^U amide, corresponding to a neutral loss of 203.08 Da consistent with cleavage of the GlcNAc residue. A second product ion at *m/z* 213.09 was consistent with the acp^3^U amide base following a further neutral loss of 132.05 Da from the ion at *m/z* 345.14 (**Figure 5E**). These successive losses provided evidence for both the GlcNAc and nucleoside moieties of the candidate. Together, the results illustrate that Glycan+RNA mode can extract intact glyconucleoside features from MS data and use diagnostic evidence from both moieties to support their assignments.

### Revealing glycoRNA features in human glioma cells

Gliomas are a heterogeneous group of brain tumors, and glycosylation has been reported to play an important role in the growth and self-renewal of glioblastoma tumor-initiating cells^38^. However, the glycans associated with small RNAs and the nucleoside modifications present in these RNAs remain poorly characterized in glioma cells. We first used rPAL to compare sialoglycoRNA signals in the human glioma cell lines U251 and LN229, with HEK293 cells included for comparison (**Figure 6A**). The sialoglycoRNA signal was significantly higher in U251 than in LN229 and did not differ significantly between U251 and HEK293.

**Figure 6.**
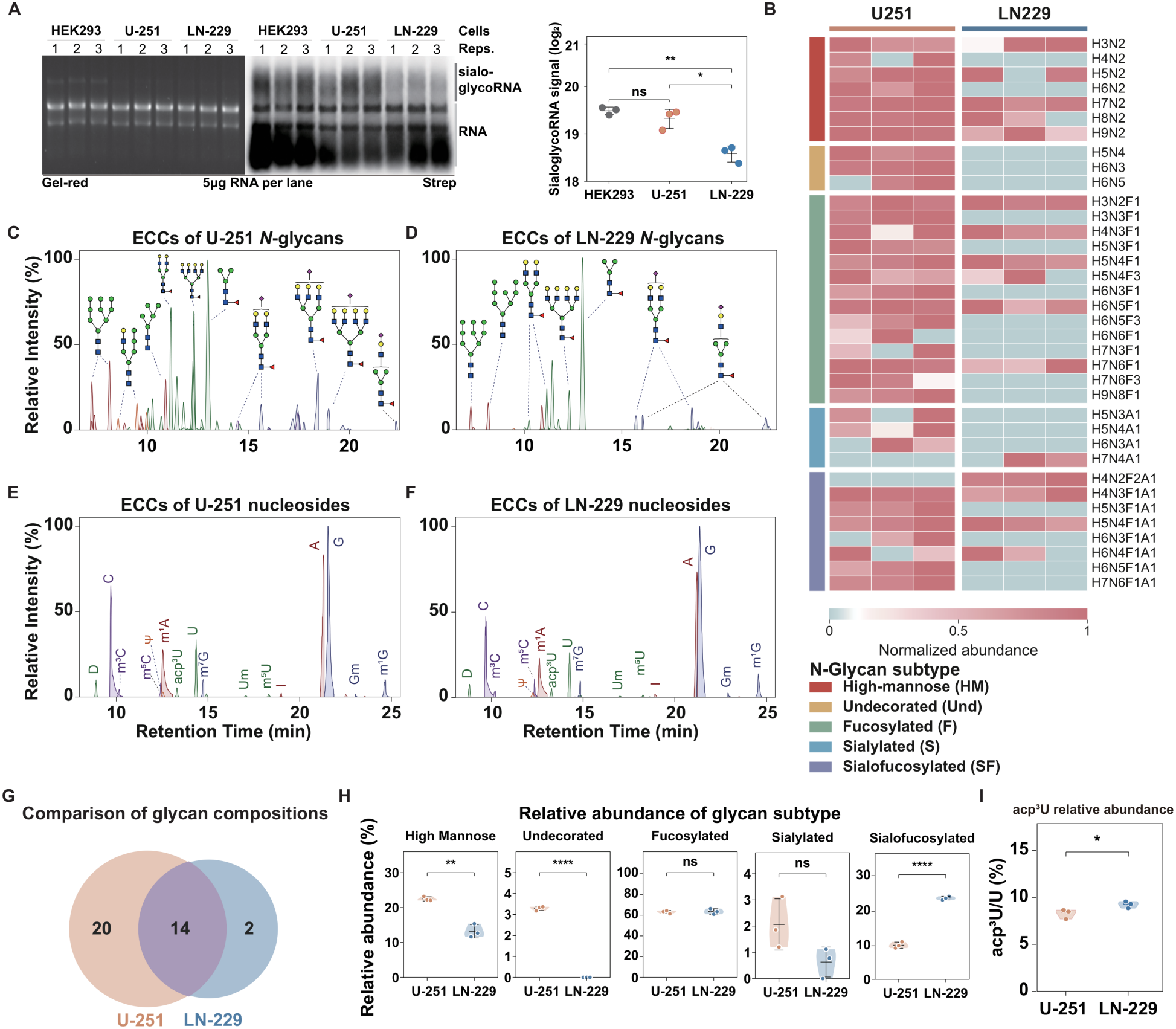
GlycoRNA and small-RNA molecular profiles in U251 and LN229 glioma cells. **(A)** RNA-optimized periodate oxidation and aldehyde labeling (rPAL) blot and quantification of sialoglycoRNA signals in HEK293, U251, and LN229 cells. GelRed staining and streptavidin detection are shown for three replicate lanes per cell line, with 5 µg RNA loaded per lane. **(B)** Heatmap of normalized abundances for selected *N*-glycan compositions from three U251 and three LN229 samples, grouped by glycan subtype. Relative abundances were calculated using the total *N*-glycan abundance within each sample. For color mapping, each row was scaled to its maximum relative abundance across all six samples. **(C, D)** ECCs of *N*-glycans released from the small-RNA fractions of U251 **(C)** and LN229 **(D)** cells. **(E, F)** ECCs of canonical and modified nucleosides from U251 **(E)** and LN229 **(F)** small-RNA digests. **(G)** Venn diagram of *N*-glycan compositions profiled in U251 and LN229. Fourteen compositions were shared, with 20 observed only in U251 and two only in LN229. **(H)** Relative abundances of high-mannose, undecorated, fucosylated, sialylated, and sialofucosylated *N*-glycans in U251 and LN229. **(I)** Comparison of acp^3^U-to-uridine (acp^3^U/U) signal ratios in U251 and LN229 cells.

To characterize these differences, we applied Glycan mode to *N*-glycans released from small RNA isolated from U251 and LN229 cells. The *N*-glycan ECCs showed different chromatographic profiles (**Figure 6C,D**). The summed MS signals for all five *N*-glycan subtypes were higher in U251 (**Figure S6**), and the heatmap of selected compositions showed higher absolute signals for many individual glycans in U251 (**Figure S7**). These measurements were consistent with the stronger rPAL signal in U251. We profiled 34 *N*-glycan compositions in U251 and 16 in LN229, with 14 shared between the two cell lines (**Figure 6G**). The lower glycosylation signal in LN229 may have limited detection of low-abundance compositions, contributing to the smaller number profiled.

To compare glycan composition across the two cell lines, we calculated the proportion of the total *N*-glycan signal accounted for by each subtype (**Figure 6H** and **Figure S8**). High-mannose *N*-glycans accounted for approximately 22% of the signal in U251 and 13% in LN229, whereas sialofucosylated *N*-glycans accounted for approximately 9% in U251 and 23% in LN229. Undecorated *N*-glycans constituted a larger proportion in U251, while the relative abundances of fucosylated and sialylated *N*-glycans did not differ significantly. The normalized composition heatmap showed differences within subtypes as well (**Figure 6B**). For example, the sialylated composition H5N4A1 and the sialofucosylated composition H4N2F2A1 showed different patterns across the two cell lines.

We next used RNA mode to profile canonical and modified nucleosides in the corresponding small RNA digests (**Figure 6E,F**). The relative abundances of m^1^A and inosine were higher in U251, whereas those of Gm, m^1^G, m^2^G, and m^2^_2_G were higher in LN229 (**Figure S9**). These differences may reflect variation in the relative abundance of small RNAs carrying each modification or in the extent to which those RNAs are modified. Given the role of acp^3^U as an *N*-glycan attachment site,^16^ we also quantified acp^3^U in both cell lines. Interestingly, U251 showed a higher sialoglycoRNA signal (**Figure 6A**) but a significantly lower acp^3^U modification level than LN229 (approximately 8.3% vs. 9.2%, **Figure 6I**). This indicates an inverse relationship between RNA glycosylation and acp^3^U modification in these two cell lines.

## Discussion

Advances in glycomics and glycoproteomics have expanded our understanding of protein glycosylation. Tools such as pGlyco3 and MSFragger-Glyco support site-specific analysis of intact glycopeptides^23,24^. In addition, GlycoNote identifies released glycans,^39^ while CandyCrunch predicts glycan structures from tandem mass spectra^22^. Early glycoRNA studies adapted established glycomics workflows to characterize glycans released from purified RNA, providing evidence that supported the discovery of glycoRNAs^3^. However, characterizing the RNA component requires analysis of modified nucleosides, and examining the point of attachment requires analysis of digestion products that preserve the sugar–nucleoside linkage. A practical limitation in glycoRNA research has therefore been the lack of dedicated software that can interpret all three types of MS data. To address this need, we developed GlycoRNA-MF, the first software tool designed specifically for glycoRNA MS data analysis. Its three modes correspond to the molecular information retained after different sample preparation procedures, allowing users to compare glycan and nucleoside profiles across samples and, when digestion preserves the sugar–nucleoside linkage, examine which sugar is attached to a given nucleoside.

GlycoRNA-MF is designed primarily for molecular feature profiling, and its scores reflect how well an observed feature matches a library target based on its isotopic pattern and available MS/MS evidence. It links each candidate to its chromatographic peak, isotope envelope, and available MS/MS spectrum, allowing users to compare its relative abundance across samples and prioritize features for further characterization. However, the workflow does not estimate a false discovery rate (FDR), so the scores support candidate assignments that require further evaluation before identification. Depending on the analyte and acquisition method, users can examine candidates with tools such as GlycanDIA Finder, GlycoNote, or NumoFinder, or manually review the chromatographic and spectral evidence^18,19,39^. One way to improve candidate assessment would be to use machine learning to interpret fragmentation patterns. CandyCrunch uses fragmentation patterns to predict glycan structures, while DeepGPO predicts tandem mass spectra for *O*-glycopeptides^22,40^. As annotated glyconucleoside spectra become available, analogous models could help distinguish candidates that share a precursor mass or a diagnostic ion by evaluating how well each candidate accounts for the observed spectrum.

GlycoRNA-MF currently supports the integrated analysis of glycan and RNA features at the level of a single sugar attached to a nucleoside. Digestion to this level preserves the modified nucleoside and its attached sugar, but information about the original glycan chain and the surrounding RNA sequence is lost. A crucial next step is therefore to extend the analysis to nucleosides carrying larger glycans and ultimately to glyco-oligonucleotides^41^. Nucleosides carrying larger glycans would retain more information about the glycan attached to a given nucleoside, while glyco-oligonucleotides could also preserve the sequence context needed to localize glycosylation within an RNA fragment. The progress will depend on advances in both experimental methods and software. Controlled nuclease digestion will be needed to generate glycan-bearing RNA fragments of suitable length, together with enrichment and chromatographic separation methods to recover these products from complex digests. MS acquisition and fragmentation strategies will also need to capture glycan-derived ions and sequence-informative RNA backbone fragments from the same precursor. In particular, RNA fragments that retain the glycan could help pinpoint its position in the sequence. Well-characterized spectra of these products could then guide the development of scoring methods that evaluate glycan composition, RNA sequence, and attachment site together.

In summary, GlycoRNA-MF brings released glycans, canonical and modified nucleosides, and intact glyconucleosides into a common MS workflow. Its three complementary modes allow users to compare glycoRNA features across samples and examine the chromatographic and spectral evidence underlying each candidate assignment. Overall, GlycoRNA-MF provides a new tool for glycoRNA profiling that can be employed to diverse biological systems and conditions.

## Methods

### Cell culture

HEK293 (ATCC), A549, LN229, and U251 cells were cultured in high-glucose Dulbecco’s modified Eagle medium (DMEM) containing glutamine and supplemented with 10% fetal bovine serum (Biological Industries), 100 U/mL penicillin, and 100 µg/mL streptomycin at 37 °C in a humidified atmosphere containing 5% CO_2_. *DTWD2*-knockout HEK293 cells were provided by Yishi Liu (Jiangnan University) and were analyzed alongside wild-type HEK293 cells.

### Total RNA extraction and small RNA isolation

Total RNA was extracted as previously described with minor modifications^3,5^. Cells grown in a 10 cm dish were lysed in 1 mL of TRIzol reagent (KeyGEN BioTECH), and the lysate was incubated at 37 °C for **5 min**. After addition of 200 µL of chloroform, the samples were vortexed and centrifuged at 12,000 rpm for 15 min at 4 °C. The aqueous phase was collected and mixed with an equal volume of isopropanol. After 10 min, the samples were centrifuged at 12,000 rpm for 10 min at 4 °C. The RNA pellet was washed with 1 mL of ice-cold 75% ethanol and resuspended in 40 µL of nuclease-free water.

To remove residual proteins, RNA was treated on a spin column with Proteinase K (Promega) diluted 1:19 and incubated at 37 °C for 45 min. The column was equilibrated at room temperature for 5 min, and the RNA was eluted twice with nuclease-free water. The combined eluates were incubated with 1.5 µg of StcE (MCE) per 50 µL of RNA solution at 37 °C for 30 min. For column cleanup, two sample volumes of RNA Binding Buffer (Zymo Research) were added and mixed by vortexing for 10 s. Two volumes of absolute ethanol, calculated relative to the combined sample and binding buffer volume, were then added and mixed for another 10 s. The mixture was loaded onto a Zymo spin column, washed, and eluted twice with water. RNA concentration was measured using a NanoDrop spectrophotometer.

To isolate small RNA, two sample volumes of adjusted binding buffer, prepared by mixing Zymo RNA Binding Buffer and absolute ethanol at a 1:1 ratio, were added to the purified total RNA. The sample was vortexed and loaded onto a Zymo spin column. The flow-through containing the small RNA fraction was collected, mixed with two volumes of absolute ethanol, and loaded onto a fresh column. The column was washed twice with 400 µL of 80% ethanol and eluted twice with nuclease-free water. The rPAL labeling and RNA blotting procedure is described in the **Supplementary Methods**.

### N-glycan release and glycomic analysis

*N*-glycans were released and purified as previously described^5,18^. For each sample, 20 µg of purified small RNA was resuspended in 100 µL of glycan release buffer containing 100 mM HEPES and 10 mM dithiothreitol (pH 7.5). The samples were heated at 100 °C for 2 min and cooled to room temperature before addition of 4 µL of PNGase F (500 U/µL, New England Biolabs). Digestion was carried out overnight at 37 °C. The released *N*-glycans were desalted using a 96-well Hypercarb porous graphitized carbon (PGC) solid-phase extraction plate (Thermo Fisher Scientific). Samples were diluted with 400 µL of 0.1% trifluoroacetic acid (TFA). The plate was conditioned sequentially with acetonitrile (ACN) and 80% ACN containing 0.1% TFA, then equilibrated with 0.1% TFA. After sample loading, the wells were washed five times with 0.1% TFA. *N*-glycans were eluted sequentially with 200 µL of 40% ACN and 200 µL of 80% ACN, both containing 0.1% TFA. The eluates were dried in a CentriVap centrifugal concentrator (Labconco).

Dried glycans were reconstituted in 20 µL of 0.1% formic acid (FA), and 4 µL was injected onto a nanoACQUITY UPLC system (Waters) equipped with a Hypercarb PGC column (1 × 100 mm, 3 µm, Thermo Fisher Scientific). The flow rate was 50 µL/min. Mobile phase A was 0.1% FA in water, and mobile phase B was 0.1% FA in 80% ACN. The gradient was 2% B for 0–2 min, 2–12% B for 2–10 min, 12–72% B for 10–44 min, 72–100% B for 44–45 min, 100% B for 45–50 min, and 100–0% B for 50–51 min, followed by 0% B until 60 min. MS data were acquired on a ZenoTOF 7600 mass spectrometer (SCIEX) in positive-ion SWATH mode with the Zeno trap enabled. Ion source gases 1 and 2 and the curtain gas were set to 20, 45, and 35 psi, respectively. MS1 spectra were acquired over *m/z* 500–2,000 with a 200 ms accumulation time. Product ion spectra were collected over *m/z* 140–1,800 across 48 SWATH windows, with an accumulation time of 15 ms per window.

### RNA digestion and SWAMNA analysis

Purified small RNA was digested to nucleosides following the SWAMNA workflow^5,19^. Briefly, 1 µg of small RNA was mixed with 20 µL of digestion buffer containing 1 mM ZnCl_2_, 1 mM MgCl_2_, and 30 mM sodium acetate (pH 7.2). The digestion mixture contained 5 mU/µL nuclease P1 (Sigma-Aldrich), 5 mU/µL shrimp alkaline phosphatase (New England Biolabs), 500 µU/µL phosphodiesterase I (Sigma-Aldrich), and 6.25 µU/µL phosphodiesterase II (Worthington Biochemical). Digestion was performed overnight at room temperature. The resulting nucleosides were purified using a 96-well Hypercarb PGC solid-phase extraction plate.

For LC–MS/MS analysis, 2 µL of each digest was injected onto a Hypercarb PGC column (1 × 100 mm, 3 µm) on a nanoACQUITY UPLC system at 50 µL/min. Mobile phase A was 0.1% FA in water, and mobile phase B was 0.1% FA in ACN. The gradient was 0% B for 0–2 min, 0–16% B for 2–20 min, 16–72% B for 20–40 min, 72–100% B for 40–42 min, 100% B for 42–52 min, and 100–0% B for 52–54 min, followed by 0% B until 65 min. MS analysis was performed on a ZenoTOF 7600 in positive electrospray mode with the Zeno trap enabled. The curtain gas, ion source gas 1, and ion source gas 2 were set to 35, 40, and 60 psi, respectively, and the source temperature was 200 °C.

### Data analysis

For the A549 benchmark, candidate *N*-glycan compositions were compared across the profiles generated by GlycoRNA-MF, GlycoGenius, and MassHunter. Features were filtered at scores >60 on a 0–100 scale. GlycoGenius isotope fitting scores were multiplied by 100 for display. See the **Supporting Information** for the benchmark parameters and score distributions (**Figures S2–S4**). Peak area was calculated by integrating the extracted ion chromatogram (EIC) of the selected ion over the peak boundaries. Peak volume was calculated by summing the intensities of coeluting ions assigned to the same feature at each retention time and integrating the resulting extracted compound chromatogram (ECC) peak. Relative peak areas from GlycoRNA-MF were compared with those from GlycoGenius, and relative peak volumes were compared with those from MassHunter. Agreement between matched peaks was assessed by linear regression and reported as *R*^2^. Glycan subtype proportions were calculated by summing the signals for compositions assigned to each subtype and dividing each sum by the total *N*-glycan signal for the corresponding profile.

Raw WIFF files from three biological replicates of each glioma cell line (U251 and LN229) were converted to mzML using MSConvert in ProteoWizard^28^. The converted data were processed with GlycoRNA-MF. Glycan features were retained if their Glycan Score was >30 and peak volume was >100. Nucleoside features were retained if their RNA Score was >60 and peak area was >100. Compositions detected in at least two of the three replicates in a cell line were retained for that cell line, and missing values were set to zero. Glycan abundance was calculated by summing the volumes of all retained peaks assigned to each composition. Relative subtype abundance was calculated by dividing the summed volume of each subtype by the total glycan volume for that replicate.

Nucleoside modification levels were calculated as the ratio of the modified nucleoside peak area to that of its corresponding canonical nucleoside (A, U, C, or G). These peak area ratios were expressed as percentages for the bar plots (**Figure 6I** and **Figure S9**). For acp^3^U, the denominator was the uridine peak area. For the glycan heatmap in **Figure 6B**, we first calculated the relative abundance of each *N*-glycan composition by dividing its abundance by the summed abundance of all *N*-glycan compositions in the same sample. For each composition, we then divided these relative abundances by their maximum across the six samples (three U251 and three LN229) to set the heatmap color scale. A value of 1 represents 100% of that composition’s maximum relative abundance, and zero remains zero. The glycan heatmap used a color scale from 0 to 1, with a midpoint of 0.11.

Statistical significance for all comparisons was assessed using unpaired, two-sided Student’s *t*-tests. All *P* values are unadjusted. Data are presented as mean ± SD. The U251 and LN229 groups each comprised three biological replicates. Significance is indicated by ns (*P* ≥ 0.05), * (*P* < 0.05), ** (*P* < 0.01), *** (*P* < 0.001), and **** (*P* < 0.0001).

### GlycoRNA-MF Framework

GlycoRNA-MF integrates library-guided extraction, annotation, scoring, and quantification of glycans, RNA nucleosides, and glyconucleosides from LC–MS data. The framework supports Glycan, RNA, and Glycan+RNA modes for DDA and DIA mzML files. Built-in and user-defined libraries provide molecular formulas, neutral monoisotopic masses, and mode-specific diagnostic ions. The workflow combines precursor chromatogram extraction, isotope validation, competing-feature resolution, fragment matching, and quantitative reporting. RNA mode supports a MODOMICS-derived library, and Glycan+RNA mode accepts user-defined glyconucleoside targets^34,36^.

Precursor and isotope chromatograms are extracted within the configured mass tolerance, retention-time range, and *m/z* range. Local maxima, peak prominence, and intervening valleys define chromatographic features. Measured M/M+1 signals, isotope spacing, and chromatographic coelution support precursor assignment. Near-mass candidates are compared using their measured masses, charge states, isotope relationships, and independent signal evidence. Shared signals are assigned to the supporting feature, and coeluting charge-state representations are grouped for quantification.

Feature quality is summarized by a five-component MS1 score:

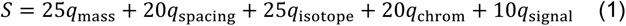

Here, the normalized component scores range from 0 to 1 and represent mass accuracy, isotope spacing and coelution, isotope distribution agreement, chromatographic peak quality, and signal quality, respectively. Their weighted sum yields a total score from 0 to 100. In Glycan mode, isotope-distribution agreement is aggregated across the peak as:

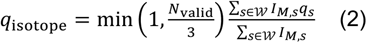

Here, *W* denotes the scoring scans, *I*(*M*,*s*) is the measured monoisotopic intensity, *q*(*s*) is the scan-level isotope-distribution agreement, and *N*(valid) is the number of isotope-supported scans. Unsupported scans contribute zero agreement while retaining their monoisotopic intensity in the denominator.

MS/MS matching uses precursor and retention-time constraints in DDA and isolation-window coverage with local chromatographic evidence in DIA. RNA assignment requires a qualified diagnostic product together with measured M/M+1 support and precursor–product coelution. Glyconucleoside annotation requires RNA and glycan diagnostic ions in the same MS/MS spectrum, supported by the local MS1 precursor.

Quantification follows feature assignment and local background correction. Glycan peak area is calculated from the representative-charge monoisotopic trace, whereas molecular-feature Volume aggregates accepted isotope channels across the configured charge states. Glyconucleosides are quantified from MS1 signals. For DIA data in RNA mode, quantification uses the assigned MS/MS product-ion chromatogram. Integration boundaries follow the return toward baseline and resolved interpeak valleys. Feature abundances are normalized within each sample, and RNA reference abundances use the corresponding same-sample nucleoside peak area.

## Acknowledgments

We gratefully acknowledge support from the National Natural Science Foundation of China (92678129, 22507114 and 2260040992), the Natural Science Foundation of Jiangsu Province (SBK20260409451), the Jiangsu Excellent Postdoctoral Program (2026ZB406), and Pengyuan Youth Star (IBSPY26008). We thank Yishi Liu (Jiangnan University) for kindly sharing the *DTWD2*-knockout cells, Tian Chen and Shifang Ren (Fudan University) for assistance with sialic acid derivatization, and Wei Cao and Ran Xie (Nanjing University) for providing the ManNAz probe.

## Author contributions

Y.X. conceived the project. Z.L., J.C., and Y.X. supervised the project and secured funding. T.W., Z.W., and P.G. performed the experiments and analyzed the data. F.Q. and L.Y. wrote the initial code. T.W. and Y.X. wrote the manuscript. Z.L., J.C. and Y.X. revised the manuscript.

## Data availability

The raw mass spectrometry data generated in this study are available in the Mass Spectrometry Interactive Virtual Environment (MassIVE) under accession MSV000104290. Previously published data from the GlcNAc-acp^3^U study are available under accession MSV000094102^16^.

## Code availability

GlycoRNA-MF along with the user guide is freely available *via* GitHub (https://github.com/GlycoAxeXie/GlycoRNA-MF).

